# CHARACTERIZATION OF LATERAL REACTIVE STEPPING IN PEOPLE WITH MULTIPLE SCLEROSIS

**DOI:** 10.64898/2026.12.13.773566

**Authors:** Jiyun Ahn, Hyunglae Lee, Daniel Peterson

**Author notes:** Corresponding author: Daniel Peterson, PhD, College of Health Solutions, Arizona State University, 425 N 5th St RM 221, Phoenix, AZ 85004, USA.

## Abstract

Multiple sclerosis (MS) is associated with impaired reactive balance, yet lateral reactive stepping responses in this population remain poorly understood. This study examined reactive stepping strategies and kinematics during lateral perturbations in people with MS (PwMS) compared to healthy controls. Methods: Fifteen PwMS and 18 age-matched healthy controls underwent lateral, from-stance surface perturbations delivered through an instrumented treadmill. Reactive stepping strategy (side vs. crossover), kinematics (latency and length of reactive step), and margin of stability at the first foot contact were assessed. Results: PwMS used the crossover step strategy significantly more frequently than controls. Strategy-specific analyses revealed that PwMS showed significantly longer step latency than controls during crossover steps, while no significant group differences were observed during side step trials. Discussion: Compared to controls, PwMS preferentially adopt crossover stepping during lateral perturbations and exhibit delayed step initiation specifically during these crossover responses. Reactive balance impairments in PwMS may be partially strategy-dependent, becoming more apparent during challenging crossover steps. These results provide insight into potential targets for lateral reactive balance interventions for PwMS.

## 1. Introduction

Multiple sclerosis (MS) is a chronic neurological disorder characterized by distinct motor impairments, including muscle weakness, spasticity, and impaired coordination (Compston and Coles, 2008). These deficits often contribute to altered gait patterns and compromised postural control, which significantly elevate the risk of falls (Gunn et al., 2013; Sosnoff et al., 2011). More than half of people with MS (PwMS) experience at least one fall within a 6-month period, which could lead to injuries, loss of independence, and increased healthcare costs (Abou et al., 2024).

Among the strategies to avoid a fall, reactive stepping plays an important role in recovering stability following an unexpected balance loss. In PwMS, however, reactive stepping is often impaired. Previous studies have identified prolonged reactive step latency and impaired postural stability following perturbations in PwMS, highlighting motor response deficits (Monaghan et al., 2022; Peterson et al., 2016; Phu et al., 2022). Despite this evidence, existing literature has focused largely on reactive balance within the sagittal plane (e.g., forward and backward, or anteroposterior). As such, the impact of MS on reactive balance in the frontal plane (e.g., leftward and rightward, or mediolateral) is poorly understood. Frontal plane reactive balance control requires complex and demanding responses. Further, mediolateral falls often occur during common daily activities such as turning, side-stepping, and changing directions (Atteya et al., 2019; Robinovitch et al., 2013). Given that lateral instability is a primary factor of lateral falls which could lead to severe injuries such as hip fractures (Yang et al., 2020), the lack of information regarding lateral reactive balance in PwMS impedes our understanding and treatment of falls in this population.

The biomechanical requirements of frontal plane reactive stepping are partially distinct from sagittal plane reactive stepping. Specifically, lateral reactive stepping requires rapid mediolateral control of the center of mass (COM) relative to the base of support (BOS), as well as coordinated loading and unloading between limbs through hip abduction and adduction (Maki et al., 2000; Mille et al., 2005). Lateral reactive stepping strategies are broadly classified based on how the BOS is repositioned relative to the direction of perturbation-induced weight loading: front crossover steps, back crossover steps, lateral side steps, and medial side steps. Front and back crossover steps occur when the unloaded, stepping limb crosses either in front of or behind the loaded, stance limb. Lateral and medial side steps are non-crossing reactive steps, with the loaded limb moved laterally toward the falling side in a lateral side step or the unloaded limb moved medially toward the loaded limb (but not crossing over) in a medial side step (Fig. 1).

**Fig. 1.**
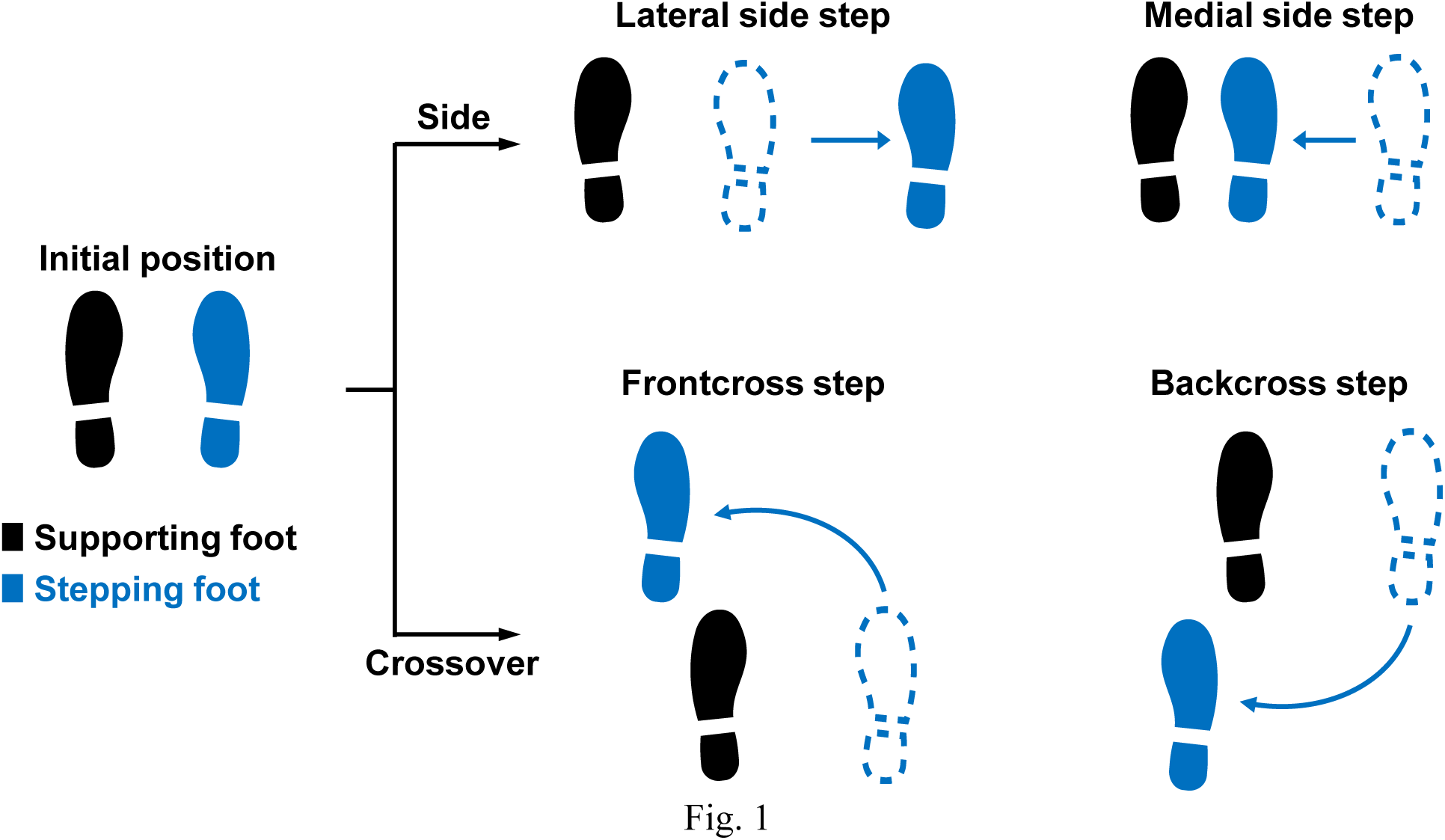
Reactive stepping strategies were classified as side steps or crossover steps based on stepping foot placement relative to the supporting foot. A lateral side step was defined as the stepping foot moving laterally toward the falling side, expanding the base of support. A medial side step was defined as the stepping foot on the unloaded side moving medially toward the falling side, narrowing the base of support. Front and back crossover steps were defined as the stepping foot crossing over the supporting foot, with the stepping foot placed in front of or behind the supporting foot, respectively.

Lateral side step strategy is generally considered to facilitate a more rapid stabilization of the COM, as it directly expands the BOS toward the falling side (Borrelli et al., 2019). However, successful execution of lateral side steps requires rapid unloading of the lead-foot and high hip abductor power from the passively loaded limb (Maki et al., 1996; Mille et al., 2005). Medial side step takes advantage of perturbation-induced weight transfer as the body is loaded toward the falling side, which passively unloads the trailing limb. This approach reduces the effort required to initiate a reactive step but provides limited BOS adjustment and is frequently followed by an additional lateral step to fully stabilize the COM. Although this medial then lateral stepping sequence may provide advantages for COM control, it requires rapid weight shifting and coordinated limb transitions, and the initial medial step delays the initiation of the BOS-adjusting lateral step. Crossover stepping is initiated with the limb passively unloaded by the perturbation, facilitating step initiation (Borrelli et al., 2019; Maki et al., 1996). However, the stepping limb must cross the supporting limb, resulting in a longer and more complex stepping trajectory and increasing the risk of interlimb collision and falls (Maki et al., 2000; Mille et al., 2005).

Previous findings regarding strategy selection during lateral reactive stepping vary across populations. For example, older adults use crossover and medial side steps more frequently than lateral side steps, potentially due to age-related declines in hip abductor strength (Inacio et al., 2019; Maki et al., 2000; Mille et al., 2005). However, crossover stepping may increase rates of interlimb collisions (Maki et al., 2000). Similarly, individuals with stroke more often use crossover steps when falling toward the paretic side, and this strategy is associated with greater fall risk (Gray et al., 2017; Handelzalts et al., 2024). Partially contrary to these results, another study indicated that people with stroke use more medial and fewer lateral side steps than healthy controls, while crossover step frequency remained comparable between groups (Gray et al., 2019). In contrast, individuals with Parkinson’s disease demonstrate a similar frequency of side step strategy as healthy controls, despite the underlying neuromuscular impairments (King and Horak, 2008).

Previous studies have also examined reactive stepping kinematics during lateral perturbations across populations. For example, older adults exhibit strategy-specific alterations in lateral reactive stepping. During lateral side steps, older adults showed similar step latency but longer step duration and greater step length than young adults, while kinematics during crossover steps are comparable between older and young adults (Mille et al., 2005). Similarly, people with stroke demonstrated compromised lateral stepping responses, including slower execution, reduced step length, and greater reliance on multiple-step recovery patterns (Gray et al., 2019; Gray et al., 2017). Individuals with Parkinson’s disease showed longer step latency, shorter step length, greater postural instability, and higher fall rate than healthy controls (King and Horak, 2008). These population-specific findings underscore the need to examine both strategy selection and stepping kinematics directly in PwMS.

To date, there is only one study that examined lateral reactive stepping in PwMS (Miller et al., 2026). It was documented that PwMS showed generally similar reactive stepping strategy selection and a higher fall incidence compared to healthy adults. Stepping kinematics, such as step latency, length, and velocity, did not differ. Although findings were meaningful, this previous study adopted a small number of participants and trials. In addition, reactive stepping was assessed using pendulum-induced lateral perturbations applied at the shoulder, which may not fully represent lateral balance losses that arise during daily movements. Further investigation using larger samples, repeated trials, and alternative perturbation methods is needed to clarify whether lateral reactive stepping strategies and kinematics differ between PwMS and healthy controls.

The purpose of this study was to characterize reactive stepping strategies, kinematics, and stability during lateral perturbations in PwMS and to examine whether and how these responses differ from those of healthy adults. Assessing the effects of MS on lateral step strategy, kinematics, and stability can inform interventions aimed at improving lateral reactive stepping and reducing fall-related injuries. It was hypothesized that 1) PwMS would use crossover stepping strategies more frequently compared to healthy controls, and 2) PwMS would exhibit delayed step initiation, shorter step length, and reduced dynamic stability across strategies compared to healthy controls.

## 2. Methods

### 2.1. Participants

PwMS were recruited in the larger Phoenix and Flagstaff area via physician referral, electronic medical records in the Phoenix VA Medical Center, discussions with support groups, and the National MS Society. This study reports baseline, lateral stepping data from a subset of MS participants who completed a reactive stepping intervention (Peterson et al., 2025). Fifteen PwMS and 18 age-matched healthy adults were recruited (Table 1). Individuals with MS were eligible if they were aged between 18 and 80 years, had no known neurological conditions other than MS, and were able to stand independently for at least 5 minutes. Disease severity, balance, cognition, and functional mobility were assessed using the European Database for Multiple Sclerosis, Patient Determined Disease Steps, Activities-specific Balance Confidence (ABC) Scale, Montreal Cognitive Assessment (MoCA), Symbol Digit Modalities Test (SDMT), and Mini Balance Evaluation Systems Test (MiniBEST). Participants provided written informed consent, and the protocol was approved by the Phoenix VA Medical Center and Arizona State University (STUDY00008325) IRBs.

**Table 1.** Demographics and clinical characteristics of two groups: multiple sclerosis (MS) and healthy controls (CON) in means (standard deviation).

| Group | MS (*n* = 15) | CON (*n* = 18) | *p*-value |
|---|---|---|---|
| Age (years) | 57.33 (13.12) | 58.33 (18.83) | 0.859 |
| Body height (m) | 1.69 (0.11) | 1.70 (0.13) | 0.780 |
| Body mass (kg) | 78.35 (17.40) | 81.00 (30.24) | 0.808 |
| Sex (male/female) | 6/9 | 7/11 | 0.162 |
| ABC | 72.12 (9.85) | 96.66 (4.92) | < 0.001 |
| MoCA | 26.13 (2.77) | 27.41 (2.21) | 0.165 |
| SDMT | 41.50 (10.10) | 52.20 (8.31) | 0.003 |
| MiniBEST | 23.13 (2.85) | 25.71 (1.83) | 0.006 |
| EDMUS | 3.80 (1.15) |  |  |
| PDDS | 1.75 (1.09) |  |  |
| Perturbation acceleration (m/s<sup>2</sup>) | 2.22 (0.29) | 2.41 (0.32) | 0.087 |

ABC: Activities-specific Balance Confidence; MoCA: Montreal Cognitive Assessment; SDMT: Symbol Digit Modalities Test; MiniBEST: Mini Balance Evaluation Systems Test; EDMUS: European Database for Multiple Sclerosis; PDDS: Patient Determined Disease Steps.
Independent *t*-test was used to compare continuous variables among groups. Dichotomous sex variable was compared between groups through Fisher’s exact test.

**Table 2.** Outcome measures for people with multiple sclerosis (MS) and healthy controls (CON) presented in mean (standard deviation). *P* values and partial eta squared (ηp^2^) were obtained from Analysis of Covariance with treadmill belt acceleration as a covariate.

| Outcome | Mean (SD) |  | *p*-value | ηp<sup>2</sup> |
|  | MS | CON |  |  |
|---|---|---|---|---|
| Side step |  |  |  |  |
| Step latency (s) | 0.229 (0.030) | 0.205 (0.029) | 0.297 | 0.075 |
| Step latency-lateral<sup>*</sup> (s) | 0.357 (0.078) | 0.310 (0.055) | 0.244 | 0.099 |
| Step length (% body height) | 0.268 (0.060) | 0.269 (0.044) | 0.722 | < 0.001 |
| Margin of stability (m) | 0.123 (0.084) | 0.157 (0.074) | 0.213 | 0.115 |
| Crossover step |  |  |  |  |
| **Step latency (s)** | **0.208 (0.017)** | **0.186 (0.015)** | **0.011** | **0.626** |
| Step length (% body height) | 0.276 (0.063) | 0.316 (0.074) | 0.304 | 0.284 |
| Margin of stability (m) | -0.001 (0.046) | 0.032 (0.051) | 0.163 | 0.243 |

<sup>\*</sup>For the mediolateral step, step latency was obtained for both the initial medial step and subsequent lateral step. Statistical significance is shown in bold.

### 2.2. Experimental protocol

Participants wore athletic footwear and were fitted with a safety harness. Clusters of reflective markers were attached to the feet, shanks, thighs, sacrum, and T12 vertebra. Lateral perturbations were delivered through rapid surface translations of an instrumented treadmill (Bertec Corporation, Columbus, OH). Participants first completed eight reactive stepping familiarization trials on the treadmill, two trials each in the forward, backward, leftward, and rightward directions. Then, participants underwent six lateral perturbation trials, including three leftward and three rightward, in randomized order (Fig. 2). Perturbation intensity was individualized for each participant during familiarization to elicit a quick reactive step without requiring support from the safety harness. Perturbation intensity can influence kinematics of the resulting step. Thus, to ensure similar perturbation intensities across MS and control groups (allowing across-group comparison), the current sample included individuals whose perturbation intensity fell within the range of 2.0-3.0 m/s^2^. The resulting mean belt accelerations did not statistically differ between groups (Table 1). Before each trial, participants stood with their feet hip-width apart. Perturbations were initiated following a random delay of 5-15 seconds, such that both timing and direction were unpredictable. Full-body kinematics were recorded using a 14-camera motion capture system at 100 Hz (Motion Analysis Corporation, Santa Rosa, CA).

**Fig. 2.**
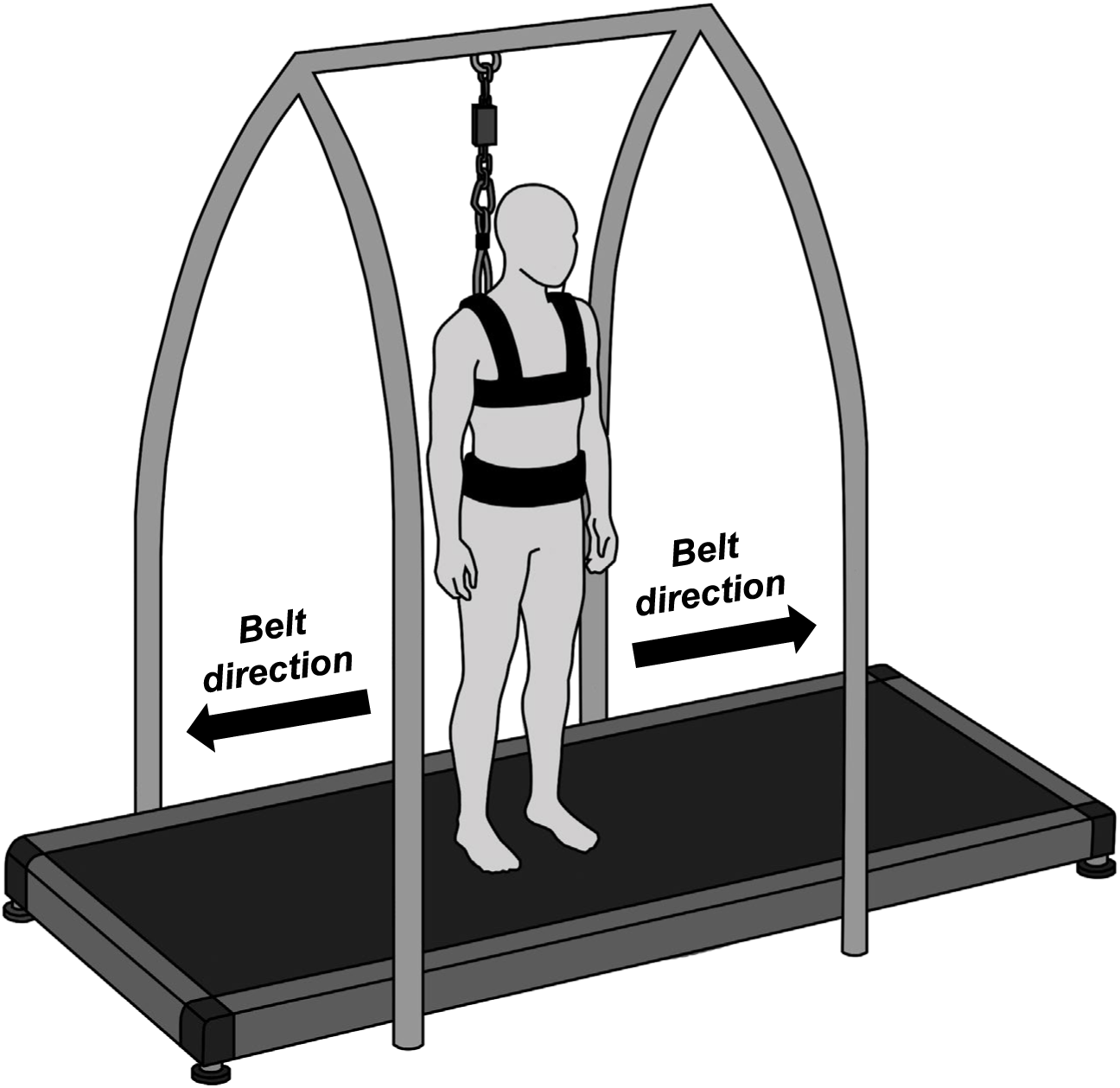
Experimental treadmill setup for lateral perturbation. Participants stood on a treadmill while secured with a safety harness. Lateral perturbation was induced by rapidly moving the treadmill belt to either the right or left direction.

### 2.3. Reactive stepping assessment

The MotionMonitor xGen software (Innovative Sports Training, Chicago, IL) was used to create subject-specific biomechanical models of the trunk and lower limbs. These data were then used to 1) visually identify reactive stepping strategy, and 2) extract reactive stepping kinematics and stability.

#### 2.3.1. Reactive stepping strategy

Reactive stepping strategy was visually classified into four categories based on stepping foot placement relative to the supporting foot: front crossover, back crossover, lateral side, and medial side step (Fig. 1). Front and back crossover steps were defined as reactive steps in which the unloaded limb moved first, and crossed over and past the supporting limb, placing the foot either anterior or posterior to the supporting foot, respectively. Front and back crossover steps were grouped as crossover strategies. Lateral side step was defined as reactive steps in which the loaded limb in the falling direction moved laterally, expanding the BOS. Medial side step was defined as reactive steps in which the unloaded limb moved medially in the falling direction, narrowing the BoS. Because all observed medial side steps were immediately followed by a subsequent lateral step involving a rapid limb transition, these sequential movements were collectively defined as a mediolateral step. Lateral and mediolateral steps were categorized as side step strategies because lateral-only steps were infrequent (see Supplementary Material). Crossover step percentage was calculated as the proportion of crossover step trials out of the six perturbation trials.

#### 2.3.2. Reactive stepping kinematics and stability

Recovery step latency was defined as the time from perturbation onset (treadmill movement onset) to the initiation of the first reactive step. Step initiation was identified when the foot marker position exceeded three standard deviations from baseline position in any direction, allowing detection of both foot lift and dragging. Step termination was when vertical foot marker position fell below three standard deviations from baseline and no further foot movement relative to the treadmill belt was detected in anteroposterior and mediolateral directions. Recovery step length was defined as the mediolateral distance covered by the stepping foot from foot off to subsequent foot contact, normalized to body height. The margin of stability (MOS) in the mediolateral direction at first foot contact (MOS_FF_) was defined as the distance between the extrapolated center of mass (xCOM) and the BOS boundary at the foot contact of the first reactive step. The xCOM was calculated as

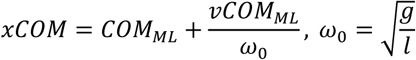

where COM_ML_ and vCOM_ML_ represent the mediolateral position and velocity of the whole-body COM, respectively, *g* represents gravitational acceleration, and *l* represents leg length (Hof, 2008). For example, during leftward falling (rightward support surface movement), MOS_FF_ was calculated as the distance between the leftmost foot and xCOM at first foot contact. For mediolateral steps, step latency of the subsequent lateral step (latency_LAT_) was also determined, and step length and MOS_FF_ were determined from the second lateral step (i.e., the step that increased BOS, rather than the initial, medial step). For each participant, outcome measures were averaged across trials within each strategy.

### 2.4. Statistical Analysis

Normality, homogeneity of variance, and homogeneity of regression slopes were checked for all outcomes using Shapiro-Wilk tests and visual inspection of residual and Q-Q plots, Levene’s test, and group×treadmill acceleration interaction, respectively.

Group differences in reactive stepping strategy, kinematics (latency and length), and stability (MOS_FF_) were assessed using a one-way analysis of covariance (ANCOVA), with group (MS vs. healthy control) as the between-subject factor. Although treadmill acceleration did not statistically differ between groups (*p* = 0.087), this variable was included as a covariate for all models given its importance in stepping outcomes. Statistical analyses were performed separately within each strategy (side and crossover steps).

To determine whether combining lateral and mediolateral steps influenced the findings, sensitivity analyses were performed after excluding lateral-only trials and repeating the group comparisons (Supplementary Materials). All statistical analyses were conducted using R software with ɑ = 0.05.

## 3. Results

There was no significant difference in demographics including age, body height, body mass, MoCA score and sex distribution between PwMS and healthy controls. PwMS showed significantly lower ABC, SDMT, and MiniBEST scores than healthy controls (Table 1).

All outcome variables met the assumptions of homogeneity of variance and regression slopes. Although some variables showed minor deviations from normality, visual inspection of residual and Q-Q plots indicated only minor departures from normality which were not expected to meaningfully affect the interpretation of results.

PwMS utilized the crossover step strategy significantly more often than control subjects (higher crossover step percentage; *p* = 0.009, Fig. 3). When analyzed by strategy, no significant group differences were observed in any outcomes during side step trials. Sensitivity analysis restricted to mediolateral steps yielded consistent results, with no significant group differences in any outcomes (Supplementary Table S2).

**Fig. 3.**
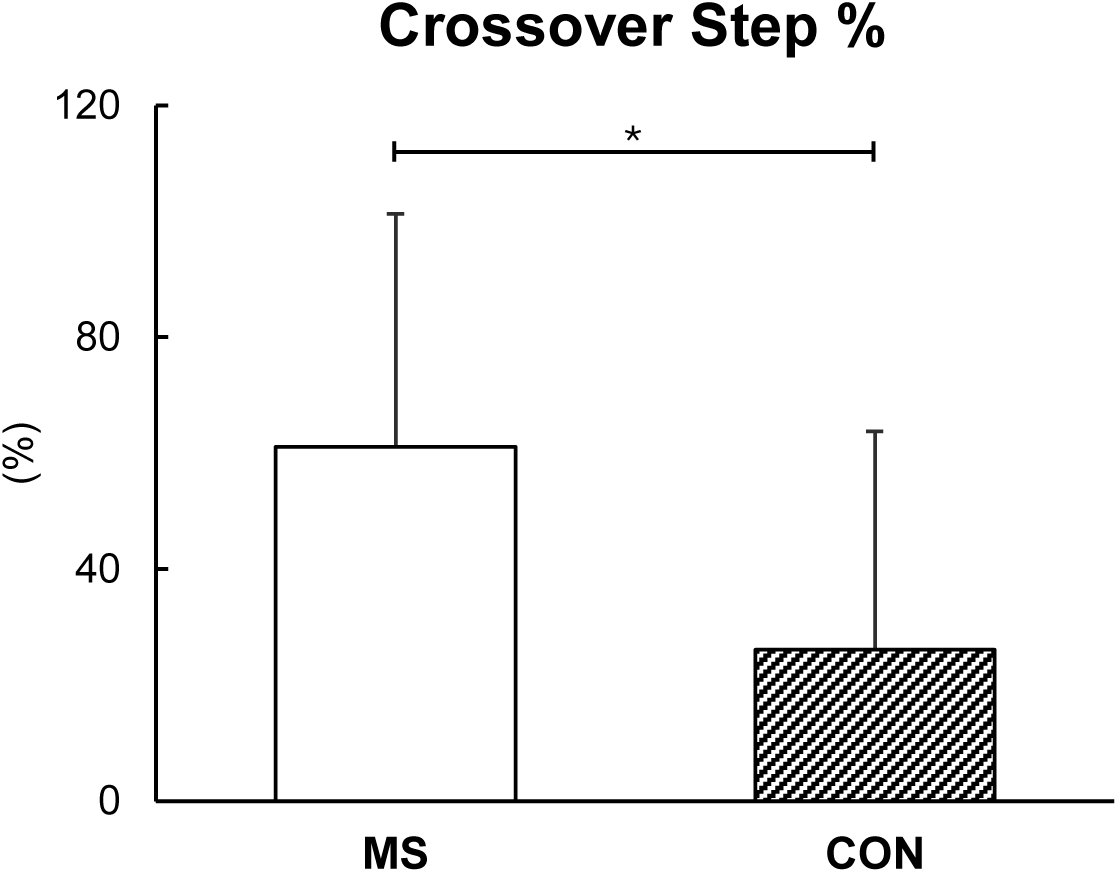
Comparison of the percentage of trials involving a crossover step strategy between people with multiple sclerosis and healthy controls. \**p* < 0.05.

**Fig. 4.**
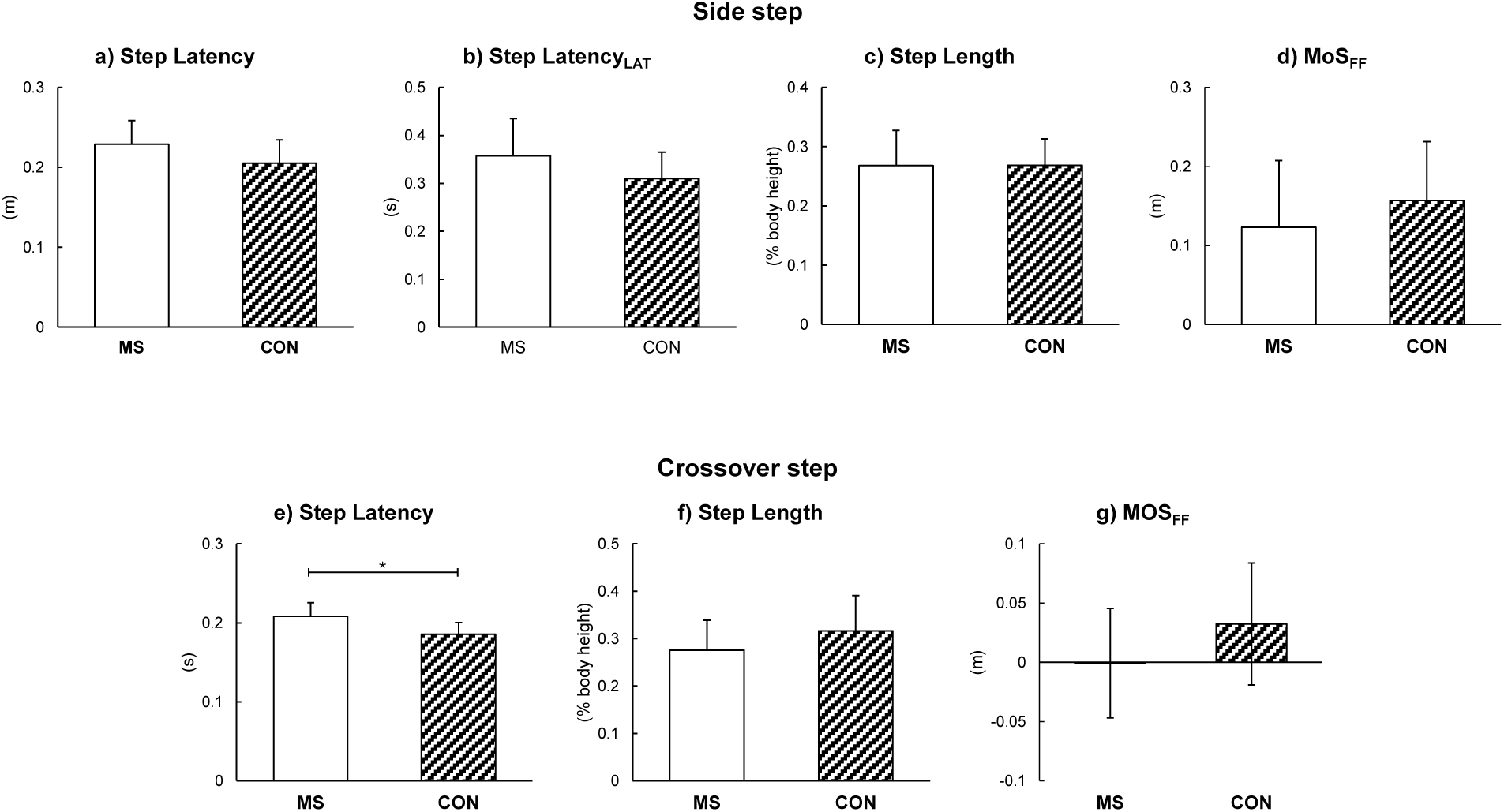
Between-group comparisons of a) reactive step latency, b) reactive step latency for the second lateral step during mediolateral step (Latency_LAT_), c) reactive step length, and d) margin of stability at the first foot contact (MOS_FF_) during side steps, and e) reactive step latency, f) reactive step length, and g) MOS_FF_ during crossover steps. For mediolateral side steps, step length and MOS_FF_ were calculated from the second lateral step. \**p* < 0.05.

During crossover step trials, PwMS displayed significantly longer reactive step latency compared to healthy controls (*p* = 0.026). Step length and MOS_FF_ were not significantly different between groups during crossover trials.

## 4. Discussion

This study characterized lateral reactive stepping strategy, kinematics, and stability in PwMS compared to healthy controls. Two main findings emerged. First, PwMS demonstrated greater use of crossover stepping compared to healthy controls. Second, when examined by strategy, step initiation was delayed in PwMS during crossover steps, while no group differences were observed during side steps. These findings suggest that lateral reactive stepping impairments in PwMS may depend on strategy type and highlight the importance of considering stepping strategy when assessing lateral reactive balance.

The greater reliance on crossover stepping observed in PwMS is generally consistent with previous findings showing that PwMS tend to rely less on side step strategies. A recent study of lateral reactive stepping in PwMS also found that medial steps occurred only in PwMS, while crossover steps were common in both PwMS and healthy controls (Miller et al., 2026). These findings suggest that strategies initiated with the unloaded limb may represent a characteristic of lateral reactive stepping in PwMS. Similar use of unloaded limb has been observed in other populations with reduced motor capacity, including in older adults (compared to young) (Maki et al., 2000; Mille et al., 2005), and stroke survivors (compared to non-stroke peers) (Gray et al., 2019). Although direct comparisons with the current findings should be made cautiously due to population differences, these findings suggest that unloaded-limb strategies may be more likely to be selected by individuals with neuromuscular impairments. This preference may reflect difficulty initiating a step with the weight-bearing limb. During lateral perturbations, body weight is rapidly displaced toward the falling side, significantly increasing the load on the leading limb. Rapid unloading this weight-bearing limb may be challenging for individuals with neuromuscular impairments. In contrast, crossover stepping is initiated by the less-loaded limb, thereby avoiding immediate unloading of the weight-bearing limb (Borrelli et al., 2021; Maki et al., 2000). Consequently, crossover stepping may be biomechanically less demanding, and PwMS may preferentially adopt such strategy as a compensatory response to accommodate limited motor capacity. Importantly however, despite its biomechanical advantage for step initiation, crossover stepping has been shown to increase the risk of limb collision or falls compared to side stepping strategies (Borrelli et al., 2021; Maki et al., 2000).

Among the kinematics and stability outcomes, a significant group difference was observed only during crossover steps, with PwMS showing longer step latency than healthy controls. No significant group differences were observed during side steps. These findings partially align with the only previous study of lateral reactive stepping in PwMS, which reported no overall group differences in step latency or step length when stepping responses were analyzed collectively (Miller et al., 2026). By analyzing stepping strategies separately, the current study identified a group difference in crossover step latency, suggesting that temporal deficits in reactive stepping among PwMS may be strategy-specific, rather than a general feature of lateral reactive stepping.

The significantly longer step latency during crossover steps observed in PwMS is consistent with previous works showing delayed reactive postural responses in PwMS during anteroposterior perturbations (Peterson et al., 2016; Phu et al., 2022). Given that prior observations were based primarily on anteroposterior perturbations, the present findings extend evidence of delayed step initiation to crossover responses following lateral perturbations, which have received relatively little attention despite the relevance of lateral instability to falls in daily life. Delayed step initiation during both anteroposterior perturbations and lateral crossover responses suggests that impaired response timing may be an important component of reactive stepping in PwMS. However, the absence of a group difference in step latency during side steps indicates that this temporal impairment should not be generalized to all lateral reactive stepping in this population.

Step length did not significantly differ between groups during crossover steps. Previous findings of reactive stepping during anteroposterior perturbations are inconsistent, with comparable (Peterson et al., 2016) and shorter (Van Liew et al., 2019) step length in PwMS than healthy controls. The mixed findings, together with the biomechanical differences between anteroposterior and lateral stepping, limit direct comparison with the present result. The lack of a group difference in the present study may reflect the spatially constrained nature of lateral reactive stepping, where side-by-side foot position limits lateral limb displacement and balance recovery requires rapid hip abduction and adduction (Inacio et al., 2019; Maki et al., 2000; Mille et al., 2005). During crossover steps, crossing one leg over the stance leg may further restrict the available spatial margin and contribute to comparable step length between groups. MOS_FF_ also did not differ between groups during crossover steps. In this study, perturbation intensity was individualized to elicit a reactive step while preventing a complete fall. The selected intensity may have been sufficient to reveal delayed step initiation but insufficient to produce detectable differences in MOS_FF_.

During side steps, no significant group difference was found in kinematic or stability outcomes. The lack of group difference in step latency may reflect a selection effect. In both groups, approximately 90% of side step trials involved mediolateral steps, in which an initial medial step was followed by a lateral step. Completing a mediolateral step requires rapid weight transfer between the limbs and high interlimb coordination. PwMS who successfully used this strategy may have represented a subgroup with relatively preserved neuromuscular function, which could have attenuated between-group difference in step latency. For step length and MOS_FF_ during side steps, the second lateral step was selected for analysis. Thus, it is possible that initial instability was partially compensated for during the preceding medial step, resulting in comparable step length and MOS_FF_ between groups.

Several limitations of this study should be considered. First, the sample size was relatively small, particularly when analyses were stratified by stepping strategy. Second, perturbation intensity was individualized to ensure participant safety, restricting direct comparisons across individuals. Nevertheless, this factor was included as a covariate to mitigate its potential confounding effect. Third, reactive stepping strategies were categorized into two broad groups, side and crossover steps, and this binary classification may oversimplify stepping behavior and potentially fail to capture more detailed characteristics of lateral reactive responses. Fourth, perturbations were delivered in a laboratory setting, which may limit generalizability of these findings to real-world lateral fall scenarios. Finally, the heterogeneity of MS symptoms across participants may have introduced variability in stepping responses that was not fully accounted for in the present study.

This study provides novel insights into lateral reactive balance control in PwMS by characterizing reactive stepping strategy, kinematics, and stability. Individuals with MS relied more on crossover stepping strategies and exhibited delayed step initiation during crossover steps compared to healthy controls. These findings suggest that reactive balance impairments in PwMS may be strategy-dependent, with deficits becoming more pronounced during crossover responses. This is particularly relevant given the high fall risk associated with crossover stepping. The current findings may inform the development of targeted interventions aimed at reducing fall risk via lateral losses of balance in PwMS.

## CRediT authorship contribution statement

Jiyun Ahn: Conceptualization, Data curation, Formal analysis, Methodology, Software, Validation, Visualization, Writing – original draft, Writing – review and editing. Hyunglae Lee: Methodology, Validation, Writing – review and editing. Daniel Peterson: Conceptualization, Funding acquisition, Investigation, Methodology, Project administration, Resources, Supervision, Validation, Writing – review and editing.

## Funding

This work was supported by the Department of Veterans Affairs Career Development Award (grant number: 5IK2RX002341). The funder had no role in the study design, data collection, analysis or interpretation of data, preparation of the manuscript, or decision to submit the article for publication.

## Declaration of generative AI and AI-assisted technologies in the manuscript preparation process

During the preparation of this work the authors used ChatGPT (OpenAI) to assist with language refinement and manuscript organization. After using this tool, the authors reviewed and edited the content as needed and take full responsibility for the content of the published article.

## Acknowledgements

The authors thank Andrew Monaghan for assistance with data collection.

## Notes

### Competing Interest Statement

The authors have declared no competing interest.

